# Fine-scale light distribution shapes temperate forest regeneration composition and structure: insights from terrestrial laser scanning and 3D radiative transfer modelling

**DOI:** 10.64898/2026.12.01.769743

**Authors:** Anne Baranger, Daniel Kukenbrink, Stuart Grieve, Harry Leung, Emily Lines

## Abstract

1. Tree regeneration is a poorly understood bottleneck in forest dynamics, and light is one of its main limiting resources under closed canopies. Light quantity should determine the extent of regeneration, whereas horizontal and vertical heterogeneity in light should shape its composition and three-dimensional structure by providing a wider range of microsites for establishment and growth. These predictions remain poorly tested because light is usually assessed with point measurements, and because its effects are hard to separate from those of the adult tree layer.
2. In 20 unmanaged temperate forest plots (Hainich National Park, Germany), we coupled terrestrial laser scanning (TLS) with a 3D radiative transfer model to simulate direct light at 0.25 m resolution. We related light quantity, horizontal heterogeneity and vertical heterogeneity within the regeneration layer (0-4.5 m) to 12 survey- and TLS-derived metrics of regeneration composition, quantity and structural complexity, at plot and subplot scales, and compared their influence with that of the adult layer.
3. TLS-derived metrics captured space filling and structural complexity that field surveys largely missed. Regeneration species richness increased with both light quantity and horizontal heterogeneity, whereas abundance increased with light quantity only. Vertical light heterogeneity was most strongly associated with regeneration structural complexity. These signals faded at the subplot scale (5 × 5 m), where temporal variability in simulated light was at least as large as its spatial variability.
4. Light and adult-layer descriptors together explained 42% of the variation in regeneration richness, abundance and complexity, in near-equal fractions with little shared variation. Adult tree richness was the main predictor of regeneration richness, whereas complexity was explained almost entirely by vertical light heterogeneity.
5. *Synthesis*. 3D distribution of light, including its heterogeneity and not only its quantity, shapes forest regeneration. Light quantity mostly relates to the extent of regeneration, horizontal heterogeneity to how many species it contains, and vertical heterogeneity to its three-dimensional structure, a dimension independent of the adult layer. Coupling TLS with radiative transfer modelling enables in-depth evaluation of the light environment of the regeneration layer, but time-integrated simulations are needed to resolve light-regeneration relationships at the microsite scale.

## 1 Introduction

Forest regeneration - the process by which juvenile trees are produced and established - is a critical and under-researched bottleneck (Lines et al. 2020) determining the future composition and structure of forests (Price et al. 2001). Juveniles are frequently omitted from or sparsely sampled in standard forest inventories, and when modelled, their dynamics are often inferred from the adult trees (Blanco and Lo 2023; Bugmann and Seidl 2022; Díaz-Yáñez et al. 2024). Yet juveniles and adults are governed by different processes that are not expected to be coupled and which may result in distinct ecological niches (Lenoir et al. 2009; Sharma et al. 2022). Indeed, regeneration is shaped by a suite of fine-scale filters – seed availability, browsing pressure, microclimate, and light – that operates at spatial scales far smaller than those characterising adult dynamics (Canham and Murphy 2016). Among those filters, light is both one of the main limiting resources under closed canopies (De Lombaerde et al. 2021) and the one most directly determined by canopy structure, and hence by forest managers through thinning and harvesting. It can be described along two complementary axes: how much light reaches the regeneration layer (light quantity), and how that light is distributed in space (light heterogeneity).

Light quantity is a major determinant of plant growth in forests, where asymmetric competition for light favours taller individuals that intercept a disproportionate share of incoming radiation (Kröner et al. 2026; Touzot et al. 2025). In closed-canopy forests, where understory light is typically low, local increases in light are expected to enhance recruitment and juvenile growth (De Lombaerde et al. 2021; Käber et al. 2023), leading to more abundant regeneration that fills a larger share of the understory volume (Nicotra et al. 1999). Species’ functional strategies can modulate this response; shade-tolerant species can maintain growth under low irradiance whereas light-demanding species are favoured in canopy openings and early successional stages (Falster et al. 2018; He et al. 2023). This knowledge, however, stems largely from species-level rankings of light requirements (Niinemets and Valladares 2006), which say little about how the spatial distribution of light shapes the regeneration community as a whole.

Beyond average quantity, spatial variation in light can generate a mosaic of microsites that differ in their suitability for regeneration (Grubb 1977). According to the resource heterogeneity hypothesis, spatially variable environments can support greater species diversity by providing a wider range of ecological niches (Allouche et al. 2012; Helbach et al. 2022). Gap-disturbance theory offers a complementary mechanism: canopy openings create transient high-light patches that allow light-demanding species to establish alongside shade-tolerant ones, increasing local coexistence (Nakashizuka 2001; Wright 2002). Together, these frameworks predict that light heterogeneity should promote regeneration diversity, provided that seed supply is not limiting (Nicotra et al. 1999). However, empirical support remains mixed: while Helbach et al. (2022) reported a positive heterogeneity–diversity relationship in the herb and shrub layers of German temperate forests, studies focusing specifically on tree regeneration have yielded less consistent results (Macdougall 1992; Nicotra et al. 1999). Light heterogeneity may also influence the three-dimensional organisation of regeneration; by concentrating growth in the best-lit patches, it should promote a more uneven and vertically stratified regeneration layer (Johnson et al. 2021; Nicotra et al. 1999). So, while light quantity is expected to set how much regeneration develops, its heterogeneity may determine which species coexist and how the regeneration layer is structurally organised, also referred to as its complexity (LaRue et al. 2023).

Yet light is only one of several ecological filters shaping regeneration, and its influence can be hard to disentangle from that of the adult tree layer. Seed production and dispersal constrain regeneration at early stages (Clark et al. 2004; Kroiss and HilleRisLambers 2015), while browsing pressure and microclimate can substantially restrict subsequent recruitment (Borkowski et al. 2017; Unkule et al. 2022). The adult tree layer affects these processes at both stages: adult tree richness can increase the diversity of seed rain (Gratzer et al. 2022), while also promoting denser canopy packing that influences light distribution and microclimate (Jucker et al. 2015). Since adult tree structure and composition influence both seed production and canopy closure, relationships between light and regeneration may partly reflect the adult layer structure. Alternatively, light may influence regeneration largely independently of conventional plot-level descriptors of adult trees (e.g. species richness, stem density, mean diameter), because these measures poorly reflect the fine-scale features that shape understory light, including canopy gaps, crown geometries and intermediate vegetation layers. Decomposing the unique and shared contributions of light and the adult layer is therefore essential to assess whether and to what extent light acts as an independent driver of regeneration.

Testing these predictions requires characterising both light and regeneration at the resolution at which they interact. To date, most light–regeneration studies have relied on Photosynthetically Active Radiation (PAR) sensors or hemispherical photographs, for example to link the distribution of light to the structure and composition of non-woody understory plants (Shen et al. 2020). These methods capture point measurements of light only at a restricted set of locations, and usually at a single height, making it impossible to directly characterise the three-dimensional (3D) light field experienced by regeneration, and even less so its spatio-temporal heterogeneity. Recent advances in high-resolution remote sensing offer an alternative. Terrestrial laser scanning (TLS) provides a spatially continuous, 3D representation of forest structure at mm-scale resolution, which can be used to simulate fine-scale 3D light distributions using ray tracing and radiative transfer approaches (Badouard et al. 2025; Kükenbrink et al. 2021; Wang et al. 2024; Zeng et al. 2019). This makes it possible to quantify light quantity, horizontal heterogeneity and vertical heterogeneity within the regeneration layer itself.

Regeneration data also face limitations: survey-derived metrics describe its quantity and composition but not how plant material is arranged in space (Lines et al. 2020), so plots with similar abundance and richness may differ markedly in vertical layering or space filling. TLS fills this gap by providing descriptors of structural complexity such as plant area density distribution and foliage height diversity (LaRue et al. 2023). Survey- and TLS-derived metrics are therefore expected to capture complementary dimensions of the regeneration layer. Combining them makes it possible to relate light to regeneration beyond abundance and size, which to our knowledge has never been explored in the literature.

High-resolution light simulations also allow us to explore the scale at which light–regeneration relationships should be analysed. Because regeneration processes act at the scale of individual microsites (Canham and Murphy 2016; Grubb 1977), aggregating light and regeneration at the plot level may dilute the signal, and relationships should strengthen at finer spatial units that better match the scale of these processes. Conversely, present-day regeneration may reflect the cumulative effects of light conditions over several years. Without a densely sampled time series, however, simulated light fields capture the canopy at only one point in time, so a single snapshot may characterize local conditions less reliably than plot-level averages. Comparing light–regeneration relationships across spatial scales is therefore needed to identify the scale at which light characterisation is ecologically meaningful.

In this study, we couple TLS data and a radiative transfer model to simulate the 3D distribution of light in multiple forest plots in a diverse temperate woodland. We compare the resulting light metrics to regeneration characterised from both field surveys and TLS, at the plot and subplot scales, while accounting for the structure and composition of the adult tree layer. We first hypothesise that survey-derived and TLS-derived metrics capture complementary dimensions of the regeneration layer, with TLS revealing aspects of structural complexity not accessible from standard inventories (**H1**). We then hypothesise that mean light quantity is the main driver of regeneration quantity; both abundance and space filling (**H2**), whereas light heterogeneity (horizontal and vertical) drives regeneration composition and structural complexity (**H3**). Because germination, survival and juvenile growth respond to conditions at the scale of individual microsites, we expect these relationships to strengthen when moving from the plot to the subplot scale (**H4**). Finally, because understory light depends on fine-scale canopy features (gaps, crown geometry, intermediate layers) that stand-level descriptors of the adult layer only partly capture, we hypothesise that light distribution explains variation in regeneration beyond that explained by the composition and stand-level structure of the adult tree layer, with little variation shared between the two (**H5**).

## 2 Material and methods

We combined terrestrial laser scanning and field surveys across 20 plots within a German temperate forest to characterise the structure and composition of the regeneration layer and to model light distribution from the top of the canopy to the ground. We reconstructed three-dimensional (3D) forest scenes from TLS data, separated woody and foliar components, and parametrised leaf area density using voxel-based methods. We simulated 3D light propagation using the Discrete anisotropic radiative transfer (DART) radiative transfer model under direct solar radiation and derived voxel-level irradiance, accounting for the differing spectral properties of tree leaves and wood. Alongside the standard survey metrics, we extracted the regeneration layer from the point clouds and characterised its structure using descriptors of space filling and complexity. From these outputs, we characterised vertical and horizontal light distributions and related them to regeneration composition, quantity, and complexity. These steps are described in the sections below and summarised in Figure 1.

**Figure 1:**
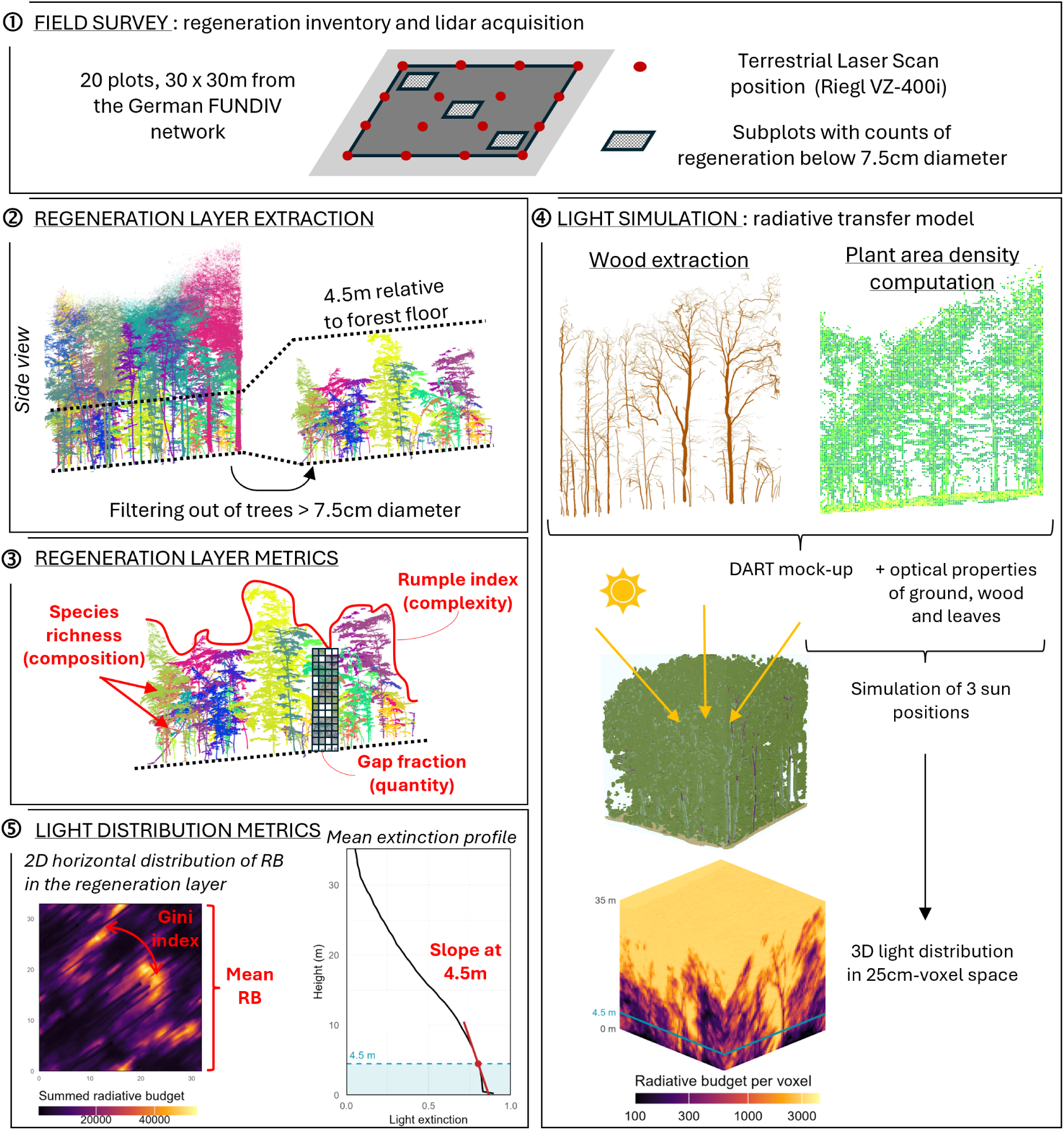
Workflow used to relate the three-dimensional light distribution to the structure and composition of the regeneration layer. Point clouds, maps and profiles are shown for one example plot. **(1)** Field survey. Each of the 20 FUNDIV plots (30 × 30 m; Hainich National Park, Germany) was scanned with a terrestrial laser scanner (Riegl VZ-400i) from at least 16 positions on an approximately 10 × 10 m grid (red dots). Tree regeneration (individuals below 7.5 cm in diameter) was counted by species and height class in three 5 × 5 m subplots along the plot diagonal (hatched squares) (Section 2.2.1 and 2.2.2). **(2)** Regeneration layer extraction. In the height-normalised point cloud, the regeneration layer was defined as all returns between 0 and 4.5 m above the forest floor, after filtering out trees larger than 7.5 cm in diameter. Colours distinguish individual plants (Section 2.2). **(3)** Regeneration layer metrics. Regeneration was described along three dimensions, each illustrated here by one metric: composition (species richness, from the survey), quantity (gap fraction, the proportion of empty 0.25 m voxels) and complexity (rumple index, the ratio of the canopy surface area to its projected ground area). The full list of metrics is given in Table 1 (Section 2.2.3). **(4)** Light simulation. The woody compartment was extracted as a mesh, and plant area density (PAD) was computed in 0.25 m voxels from the remaining returns. Together with the terrain and the optical properties of ground, wood and leaves, these formed the scene (mock-up) of the DART radiative transfer model. Direct solar radiation was simulated for three sun positions (10:00, 13:00 and 16:00 on 21 June), giving the radiative budget (RB, W.m*^−^*^2^) of each 0.25 m voxel (Section 2.3). **(5)** Light distribution metrics. RB was summed over the regeneration layer (0–4.5 m) in each voxel column to produce a horizontal map, from which light quantity (mean RB) and horizontal heterogeneity (Gini index) were derived. Vertical heterogeneity was described by the slope of the mean light extinction profile at 4.5 m, the top of the regeneration layer (blue dashed line) (Section 2.4).

**Table 1:** Regeneration layer metrics, grouped by dimension.

| Dimension | Metric | Source | Definition |
|---|---|---|---|
| Composition | Richness total | Inventory | Total number of species in regeneration layer |
|  | Sapling richness | Inventory | Number of species >50 cm in regeneration layer |
|  | Shannon index | Inventory | Diversity index measuring the species evenness |
|  | Shade tolerance (CWM) | Inventory | Community-weighted mean of shade tolerance |
| Quantity | Abundance | Inventory | Number of individuals |
|  | Sapling abundance | Inventory | Number of individuals >50 cm |
|  | Height increment | Inventory | Mean annual height increment |
|  | Gap fraction | TLS | Proportion of empty 0.25 m voxels (0–4.5 m) |
| Complexity | Vertical distribution | Inventory | Shannon diversity of individuals among height classes |
|  | Foliage height diversity | TLS | Shannon diversity of the vertical PAD profile (0–4.5 m) |
|  | Rumple index | TLS | Canopy surface area / ground area (0–4.5 m) |
|  | PAD variability | TLS | CV of column-wise PAD sums |

### 2.1 Study sites

We conducted our analysis in a temperate forest located in central Germany, in Hainich National Park (51°5’N, 10°27’E; approximately 500 m above sea level). This old-growth forest is mostly dominated by European beech (*Fagus sylvatica*) and has not experienced forest management since the establishment of the park 30 years ago (see park’s website). We selected 20 plots of 30 x 30 m from the FUNDIV network implemented in this national park (Baeten et al. 2013). These plots were implemented to represent a gradient of tree diversity, allowing us to sample sites with one to four dominant tree species. In most plots, *Fagus sylvatica* was present in combination with one or more of *Fraxinus excelsior*, *Acer pseudoplatanus*, and *Quercus petraea* (see Table S1 for detailed species composition). We visited each of the 20 plots in late August 2025, in leaf-on condition, and performed two types of surveys: terrestrial laser scanning and regeneration survey.

### 2.2 Characterisation of forest regeneration layer

The regeneration layer was defined in a non-restrictive way, encompassing both non-established and established regeneration. In the survey, we considered all individual tree species below 7.5 cm diameter at breast height (dbh) as regeneration. In the TLS dataset, we treat all points below 4.5 m as regeneration, after filtering out ground points and trunk structures of trees with dbh > 7.5 cm (see details in sections 2.2.2 and 2.2.3). Drawing on our field experience we set the height threshold at 4.5 m since it suited the forest we sampled, where the high dense canopy (>30 m) allowed saplings to grow tall whilst remaining clearly in the understory. We assumed that lower branches made only a minor contribution to this layer (see discussion, section 4.2).

#### 2.2.1 Regeneration survey

In each of the 20 plots, we established three 5 x 5 m subplots positioned along the plot diagonal from the northwest to the southeast corner: one centred at one-quarter of the distance along the diagonal, one at the midpoint, and one at three-quarters of the distance. We divided each subplot into four smaller quadrats of 2.5 x 2.5 m, to facilitate the regeneration inventory. Within each quadrat, we surveyed five regeneration categories and counted all individuals per species in each category. The first class comprised current-year seedlings. The four remaining classes grouped individuals according to their height: 0-50 cm, 51-150 cm, 151-300 cm, and above 300 cm and with a dbh lower than 7.5 cm (adapted from Unkule et al. 2022). For each category, we measured the annual growth increment of one individual per species per quadrat, chosen randomly, estimated as the distance between the two most recent leaf scars. All measures were averaged between the four quadrats at the subplot and the plot scale, and across species to get total abundance and mean height increment.

We also visually assessed the regeneration percentage cover in each subplot. Plot-level cover was the mean of its three subplots. Cover was then divided evenly into terciles across the total observed range to define three regeneration cover classes (low, medium and high), separately for plots and for subplots, so that each class contained the same number of sampling units.

#### 2.2.2 LiDAR acquisition and characterization of regeneration structure

##### TLS data

We acquired 3D point clouds of plots using TLS. We collected data with a Riegl VZ-400i scanner (RIEGL Laser Measurement Systems GmbH, Horn, Austria) operating at a pulse repetition rate of 600 kHz. For each plot, we conducted scans from a minimum of 16 positions, combining upright and tilted configurations arranged approximately on a 10 x 10 m grid (Wilkes et al. 2017). We added additional scan positions when necessary to ensure complete coverage of the forest structure and minimise occlusion, and scanned only under low wind conditions, when there was no visible movement in the tree canopies. We performed post-processing, including scan alignment and point cloud registration, using RiScan Pro (v.2.21.3; RIEGL). The different scans were then merged into one point cloud per plot, which was subsampled at 1 cm-resolution and points where reflectance was below -20 dB were filtered out. The point cloud was cropped around the scan positions, to capture the 30 x 30 m footprint of the FUNDIV plot, within which the forest inventory data was collected.

##### Pre-processing and plant area density computation

For each point cloud, we separated the ground, wood and leaf points. First, we extracted ground from the point cloud using a cloth simulation filtering algorithm (Zhang et al. 2016) implemented in CloudCompare (*3D Point Cloud and Mesh Processing Software Open Source Project* 2026), using a resolution of 0.5 m. We resampled the resulting mesh to a density of 1500 points m*^−^*^2^ to build a rasterised digital terrain model (DTM). We then used the tree triangular meshes generated by instance tree segmentation in RayCloudTools (Lowe et al. 2021; Lowe and Stepanas 2021) to represent the woody components of the plot as a single mesh. Finally, we voxelised the raw point cloud and computed the plant area density (PAD, *m*^2^*/m*^3^) for each 0.25 m-voxel using the AMAPVox software implemented in an R package (Vincent et al. 2017). AMAPVox algorithm traces laser pulses through a predefined voxel grid and estimates, for each voxel, the local transmittance as the ratio of exiting to entering energy, normalised by the mean optical path length. We configured AMAPVox to voxelise only points located more than 0.25 m from both the wood mesh and the DTM, thereby minimising the contribution of woody vegetation and herbaceous plants to plant area density (PAD) estimates. Here, PAD voxels were restricted as much as possible to leaf points, which makes our PAD estimates a good proxy of leaf area density; however since wood-leaf separation was imperfect we strictly refer to this as PAD (see detailed settings of AMAPVox in SI, section S2). To control for the differences in plots’ topography, we height normalised the raw point clouds and the voxelised leaf compartments using the rasterised DTM. From both, we extracted the regeneration layer as the points/voxels ranging between 0 and 4.5 m. Using the RayCloudTools segmentation output as a starting point, we manually segmented out trees with a dbh higher than 7.5 cm from the extracted regeneration point cloud.

#### 2.2.3 Regeneration layer metrics

Regeneration was described by 12 inventory-derived and TLS-derived metrics, that characterised (i) the composition, (ii) the quantity (in terms of individual abundance and volumetric abundance) and (iii) the complexity of regeneration (Table 1), with each component described by four metrics. All metrics were computed at both plot and subplot scale.

Composition was described only by survey-derived metrics. (i) Total species richness and (ii) sapling richness were, respectively, the number of species in the whole regeneration counts and in the individuals in height-class taller than 50 cm. (iii) Shannon index was computed from species abundances and (iv) community-weighted mean shade tolerance was obtained by weighting each species’ shade tolerance (1-5 scale, extracted from Niinemets and Valladares 2006) by its abundance, both were computed for all individuals. Quantity was described by survey-derived and TLS-derived metrics. (i) Total abundance and (ii) sapling abundance were the total number of individuals or saplings, respectively. (iii) Mean height increment was the average mean annual increment across measured individuals. From TLS data we computed (iv) gap fraction, which represents the “volumetric emptiness”. To compute this, we voxelised the regeneration layer into 0.25 m-voxels either occupied or unoccupied, if they contained at least a point or not. Gap fraction was then calculated as the proportion of voxels that were unoccupied.

Complexity was described by survey-derived and TLS-derived metrics. (i) Vertical distribution of regeneration was quantified as the Shannon index of the number of individuals across height classes. It is highest when individuals are evenly spread among height classes. (ii) Foliage height diversity was the Shannon index of the vertical PAD profile, i.e. the proportion of the layer’s PAD in each 0.25 m stratum; where empty strata had a cumulated PAD of 0 (Adnan et al. 2021). (iii) Rumple index was computed from a 0.1 m canopy height model of the regeneration layer. It is the ratio of the three-dimensional surface area of the canopy height model to its projected ground area (Kane et al. 2010). (iv) Finally, we computed the coefficient of variation of the “regeneration PAD surface”, referred to as PAD variability; we summed the regeneration layer PAD voxels vertically into a two-dimensional PAD grid and computed the coefficient of variation of this grid.

### 2.3 Modelling of 3D light distribution

To assess light distribution and its spatial heterogeneity within each forest plot, we used a radiative transfer model to simulate the plot-scale radiative budget. We provide below a concise description of the model and the parameterisation of scene optical properties. This method closely follows previous studies (Badouard et al. 2025; Kükenbrink et al. 2021) and the main steps are illustrated in Figure 1.

#### 2.3.1 Parametrisation of the radiative transfer model DART

We used the Discrete Anisotropic Radiative Transfer model (DART; v5.10.9, Gastellu-Etchegorry et al. 2015) to simulate the propagation of direct solar radiation within forest landscapes reconstructed from TLS data. DART is a physics-based 3D radiative transfer model designed to represent heterogeneous landscapes and compute energy fluxes within complex scenes. The simulation workflow comprised two main components: (i) modelling of the light regime and (ii) representation of the forest structure and its optical properties.

##### Modelling of the light regime

We simulated radiative transfer with the DART flux-tracking mode. Atmospheric transmission was computed with standard gas and aerosol profiles from the MODTRAN database (USSTD76 model; Berk et al. 2014), but the diffuse sky component was set to zero (SKYL = 0), so that the scenes were illuminated only by the direct solar beam. We chose direct illumination because it is the main source of horizontal and vertical light heterogeneity in forest understories, through sunflecks and the shade cast by individual crowns (Canham et al. 1990; Chazdon 1988), which was the focus of this study. We restricted simulations to photosynthetically active radiation (PAR; 400–700 nm), represented as a single spectral band, and radiation within the scene was scattered by leaves, wood and soil. We georeferenced the model to the study site and simulated solar illumination for the longest day of the year - 21 June - three times for each plot, at 10:00, 13:00 and 16:00 (local time; UTC+2).

##### Representation of the forest landscape and optical properties

DART represents scene elements either as turbid voxels or as discrete triangular elements of arbitrary size; triangles are used for objects that do not satisfy the turbid medium assumption. These two representations correspond to two types of radiative interaction, (i) volume interactions within turbid voxels and (ii) surface interactions on triangular elements. Each of our 20 forest scenes was represented as a 3D heterogeneous 0.25 m-voxel grid of approximately 30 × 30 m, in which both representations were combined to model the three main scene components: the terrain, from a digital terrain model (triangles); trunks and branches (triangles); and leaves (turbid voxels). Each scene element was attributed optical properties. DART then computed the 3D radiative budget of each voxel, expressed in W m*^−^*^2^.

The digital terrain model was imported as a point cloud (see Section 2.2.2) into DART using the “DEM generator” tool, which builds a triangle mesh on it. We assigned soil optical properties from the DART database using the ‘soil vegetation’ model, which is one of the default parameterisations for forest scenes. Very little light was reflected from the ground towards the regeneration layer (based on checking the outgoing radiation of ground voxels).

We modelled tree trunks and large branches as discrete opaque triangle meshes derived from the triangular mesh computed with RayCloudTools (Section 2.2.2). We assigned optical properties from the DART database, using ‘broadleaf bark’ spectra.

We represented leaves using turbid medium voxels with a plagiophile angle distribution (matching AMAPVox settings, SI, section S2) and assigned optical properties using the default “mixed forest” from the DART database. Each voxel had a PAD computed from AMAPVox and that modulated the turbid medium properties.

Finally, to reduce edge effects we replicated the scene on all sides of its boundaries to approximate a continuous forest stand.

### 2.4 Light distribution metrics

#### Simulation pre-processing

For each plot, DART returned the radiative budget of each 0.25 m voxel, i.e. the radiation entering the voxel in W.m*^−^*^2^. Each voxel column was height-normalised using the digital terrain model, so that the first voxel of each column was at ground level.

We computed three metrics, describing light quantity and its horizontal and vertical heterogeneity respectively, for each plot, subplot and time step. For most analyses, we relied solely on metrics from the 13:00 simulation and used the other two time steps to evaluate temporal variability. Three additional metrics were also computed but not presented in the main text (see SI, Table S2).

#### Light quantity

For each voxel column, the radiative budget was summed column-wise in the regeneration layer (0-4.5 m), giving a two-dimensional horizontal distribution of the radiative budget (Fig. 1, step 5). The mean radiative budget was the average of this 2D horizontal distribution (whole plot or subplot).

#### Horizontal heterogeneity

Horizontal heterogeneity of light was described by a metric computed on the 2D horizontal distribution of radiative budget of the regeneration layer.

We then computed the Gini index of the 0-4.5 m layer radiative budget:

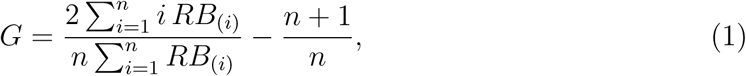

where *RB*_(_*_i_*_)_ are the radiative budget values in the 0-4.5 m layer sorted in increasing order and *n* the number of values. *G* is 0 when light is evenly distributed among columns and tends to 1 when it is concentrated in a few columns, such as canopy gaps.

#### Vertical heterogeneity

The slope of the extinction profile at 4.5 m (the top of the regeneration layer) was used to characterise the vertical light heterogeneity, hereafter ‘light profile slope’ (Fig. 1, step 5). This was computed by central finite differences on the interpolated profile, [*E*(*z*_ref_ + Δ*z*) *− E*(*z*_ref_ *−* Δ*z*)] */*2Δ*z*, with Δ*z* = 0.25 m. Its sign was reversed so that higher values indicate a faster increase in extinction with depth, i.e. a steeper vertical light gradient around the top of the regeneration layer, indicating higher heterogeneity in light environment in the z direction.

### 2.5 Adult layer metrics

We inventoried all adult trees in the plot along with their species and calculated three metrics characterising the structure and composition of the adult layer. The inventory recorded all trees with a dbh *≥* 7.5 cm, with their species, dbh and status (alive, dead or recruited). Accounting only for living trees and using previous inventory performed in 2017 (Baeten et al. 2013), we computed for each plot: 1) abundance of living trees; 2) adult species richness; 3) mean dbh.

### 2.6 Statistical analysis

All analyses were performed at the plot level (*n* = 20) unless stated otherwise, using light distribution metrics and regeneration metrics. The mean radiative budget was log-transformed in all the analyses.

#### 2.6.1 Principal component analyses of regeneration and light distribution metrics

To test the complementarity of survey- and TLS-derived metrics characterising the regeneration layer (**H1**), we performed a principal component analysis (PCA) on the 12 regeneration metrics (Table 1 and Section 2.2.3), centred and scaled prior to analysis, and examined whether the two types of metrics loaded on distinct axes. Differences in PCA scores among the plot regeneration cover classes were tested along the first two axes with Kruskal-Wallis (KW) tests. Pairwise associations among variables were assessed with Pearson correlations, with Bonferroni-correction for multiple comparisons.

#### 2.6.2 Light distribution metrics and adult layer effects on regeneration layer metrics

To test **H2** and **H3**, we estimated the effect of each of the three selected light metrics on each of the 12 regeneration metrics separately, using simple linear models in which both response and predictor were standardised (z-scores). Given the small number of plots, fitting each pair separately avoided overfitting and enabled coefficient comparison across predictor pairs. Uncertainty was estimated by non-parametric bootstrap: plots were resampled with replacement (*B* = 1000) and the model refitted each time. We report the mean coefficient with its 50 % and 95 % percentile intervals. Two-sided bootstrap *p*-values were computed as twice the proportion of bootstrap coefficients on the opposite side of zero from the median, bounded below by 1*/*(*B* + 1). Effects with *p <* 0.1 were considered to provide marginal evidence of an association.

To assess the effect of scale (**H4**), the same procedure was applied at the subplot scale with linear mixed models including a random intercept for plot (Bates et al. 2015). Finally, to compare light associations with properties of the adult layer, the same modelling approach was applied separately to the metrics describing the adult trees (section 2.5).

#### 2.6.3 Redundancy analysis and variance partitioning

To test the relative contributions of light distribution and adult layer structure to regeneration structure (**H5**) we used a redundancy analysis (RDA) and variance partitioning (Lai et al. 2022). Regeneration was summarised by three response variables, each representing one of the three explored dimensions: total species richness for composition, abundance for quantity, and rumple index for structural complexity. The explanatory variables formed two groups. The light metrics comprised mean radiative budget, Gini index and light profile slope. The adult group comprised adult species richness, mean dbh and abundance. All variables were standardised, and collinearity among explanatory variables was checked with variance inflation factors, with VIF > 10 considered indicative of problematic collinearity.

Significance of the full multivariate RDA was assessed with 999 permutations. Using adjusted *R*^2^, the explained variance was partitioned into four fractions: the unique effect of light, the shared effect, the unique effect of adults and the residuals. Unique fractions were tested with partial RDAs conditioned on the other group (999 permutations). The shared fraction cannot be tested, and negative adjusted fractions were interpreted as zero.

The same partitioning was then performed for each response separately, with Holm correction across the three responses to account for repeated tests. Within each univariate model, the individual contribution of each predictor was quantified by hierarchical partitioning of the adjusted *R*^2^ (Lai et al. 2022). Contributions were tested with 999 permutations and Holm-corrected across predictors within each response. Given the small sample size, the stability of all fractions and individual contributions was assessed with a leave-one-out jackknife. This yielded approximate 95 % confidence intervals and identified the most influential plot.

All analyses were performed in R [4.5.1] (R Core Team 2022). We used the packages rdacca.hp (Lai et al. 2022) and lme4 (Bates et al. 2015).

## 3 Results

### 3.1 Complementarity of TLS- and survey-derived metrics for characterising regeneration (H1)

The first PCA factorial plane performed on the regeneration descriptors - combining field-based and LiDAR-derived metrics at the plot level - accounted for 60.3% of the total variance (PC1: 38.7%; PC2: 21.6%; Fig. 2). Most LiDAR-derived metrics were primarily aligned with PC1 (rumple index, total PAD, coefficient of variation of PAD and gap fraction), along with survey-derived total and sapling richness; foliage height diversity was the only LiDAR metric not aligning with PC1. Survey-derived regeneration metrics were more evenly split between PC1 and PC2. Several descriptors were strongly correlated pairwise, namely the regeneration coefficient of variation of PAD and gap fraction (Pearson correlation r = 0.88), total PAD and rumple index (r = 0.69), and total and sapling richness (r = 0.84; all Bonferroni-corrected p-values *p*<0.001). Marginal boxplots indicated that PC1 separated plots according to regeneration cover, scores increasing consistently across the three cover levels (Kruskal–Wallis: p-value < 0.01), whereas PC2 did not (p-value > 0.1).

**Figure 2:**
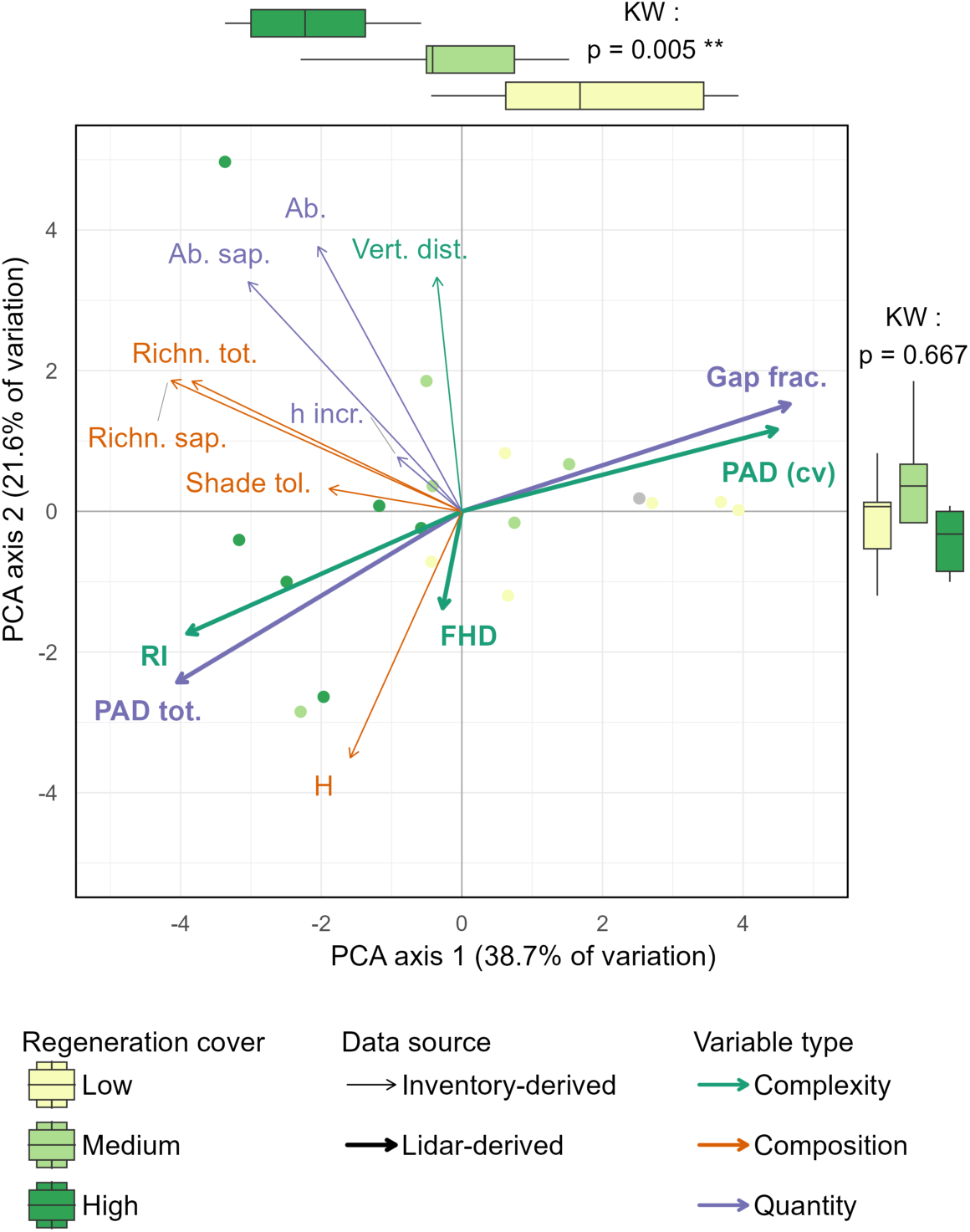
First factorial plane of the principal component analysis of regeneration metrics (Table 1). Points are forest plots, coloured by regeneration cover category based on field visual assessment. Arrows show the loadings of the descriptors and their colours indicate the variable type, and line width indicates the data source: LiDAR- or inventory-derived. Side box plots show the distribution of PC1 (top) and PC2 (right) scores for each of the three regeneration cover categories. Differences among categories were tested with Kruskal–Wallis tests, whose significance levels are given next to each box plot (*** p < 0.001, ** p < 0.01, * p < 0.05, ns: not significant). Abbreviations: Ab., abundance; Ab. sap., abundance of saplings; FHD, foliage height diversity; Gap frac., gap fraction; H, Shannon diversity index; h incr., height increment; PAD, plant area density; PAD (cv), coefficient of variation of PAD; PAD tot., total PAD; Richn. sap., species richness of saplings; Richn. tot., total species richness; RI, rumple index; Shade tol., community-weighted mean of shade tolerance; Vert. dist., vertical distribution.

### 3.2 Mean radiative budget and Gini index are the light metrics most associated with regeneration composition (H2&H3)

Regeneration composition was related to light quantity and horizontal heterogeneity, characterised by mean radiative budget and Gini index respectively (Fig. 3). Total species richness and sapling richness both increased with mean radiative budget (standardised coefficients of the linear models and their bootstrapped 95% confidence intervals: *β* = 0.46 [0.21, 0.74] and *β* = 0.39 [0.13, 0.62], respectively; bootstrapped p-values: p < 0.05 and p < 0.1, respectively) and the Gini index (*β* = 0.46 [0.16, 0.72] and *β* = 0.49 [0.11, 0.76], respectively; bootstrapped p-values: p < 0.05 and p < 0.1, respectively). In contrast, neither the Shannon index nor the community-weighted mean of shade tolerance showed any detectable relationship with the light descriptors, apart from a weak effect of light profile slope on Shannon diversity (*β*= 0.31 [0.08,0.64], p < 0.1). The vertical heterogeneity of the light therefore exerted a weak filtering effect on the composition of the regeneration layer.

**Figure 3:**
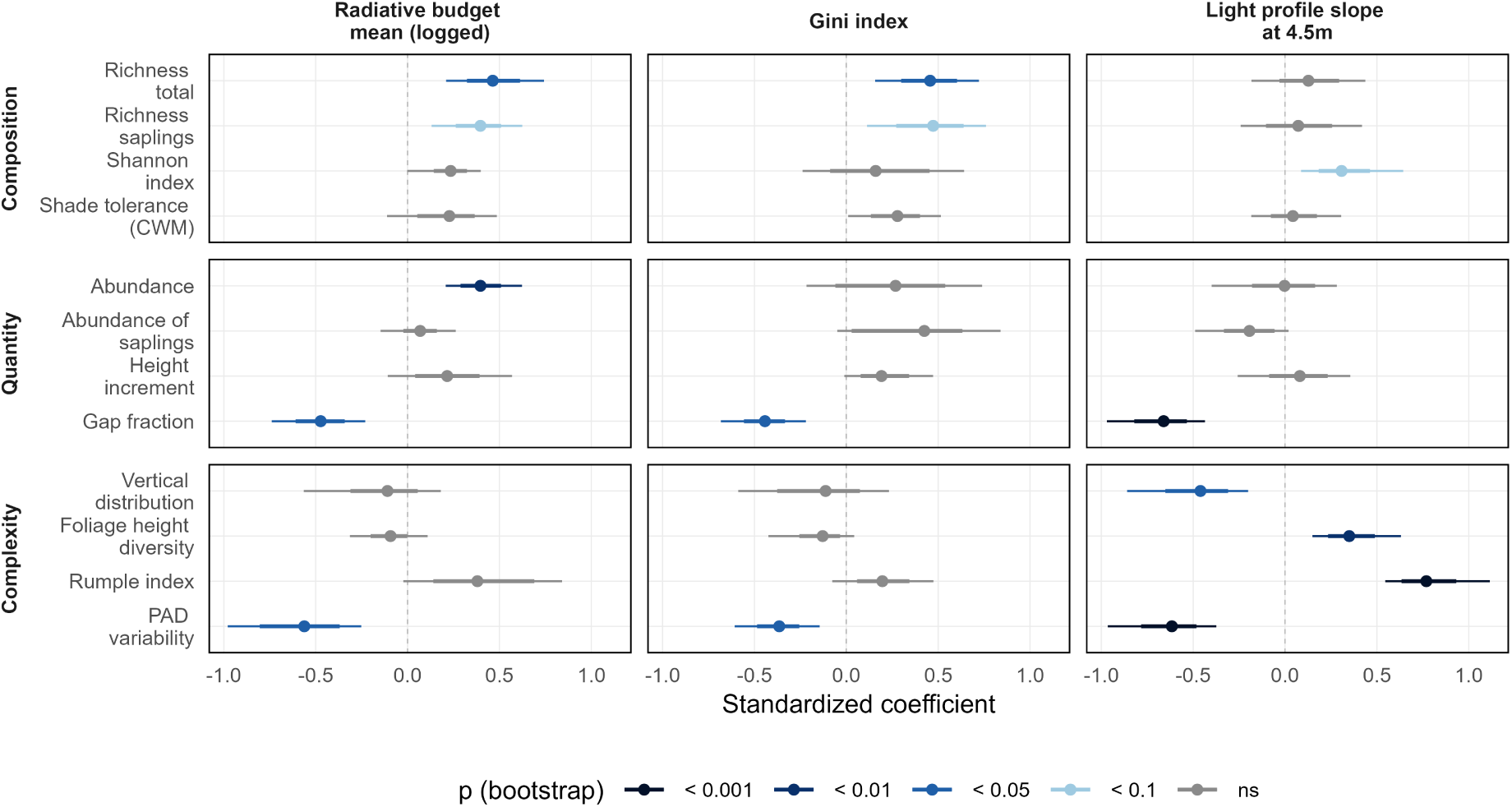
Standardised coefficients of the linear models relating regeneration metrics to light distribution metrics. Each row corresponds to a regeneration metric (response variable) and each column to a light distribution metric (explanatory variable). Points show the mean bootstrap estimate of each coefficient; thick segments show the 50% bootstrap percentile intervals and thin segments the 95% bootstrap percentile intervals. Colours indicate the significance level of the bootstrap p-values.

### 3.3 Light quantity and heterogeneity explain regeneration layer quantity and complexity (H2&H3)

As expected, the quantity of regeneration responded to light availability (Fig. 3): abundance increased with mean radiative budget (*β* = 0.39, 95% CI [0.21, 0.62], *p <* 0.01). In addition, gap fraction within the regeneration layer decreased with higher mean radiative budget (*β* = *−*0.46 [-0.74,-0.23], *p* = 0.022), Gini index (*β* = *−*0.44 [-0.68,-0.22], *p* = 0.026), and light profile slope (*β* = *−*0.64 [-0.97,-0.44], *p <* 0.001), indicating greater space filling under both higher light quantity and higher light heterogeneity. This suggests a resource concentration effect, with regeneration developing preferentially in the best-lit patches rather than diffusely across the plot. Structural complexity of the regeneration layer was shaped by both light quantity and light heterogeneity (Fig. 3), as shown by the consistent decrease in the coefficient of variation of PAD with increasing mean radiative budget (*β* = *−*0.57 [-0.98,-0.25], *p <* 0.05), Gini index (*β* = *−*0.37 [-0.61,-0.15], *p <* 0.05), and light profile slope (*β* = *−*0.60 [-0.96,-0.37], *p <* 0.001). Vertical light heterogeneity (i.e. light profile slope) was also associated with other structural complexity metrics: higher light profile slope was associated with a higher rumple index (*β* = 0.74 [0.55, 1.11], *p <* 0.001), higher foliage height diversity (*β* = 0.36 [0.15, 0.63], *p <* 0.01), and a lower vertical distribution of regeneration (*β* = *−*0.46 [-0.86,-0.20], *p <* 0.05). Together, these results suggest that the structural complexity of the regeneration layer is more strongly associated with vertical light heterogeneity than with the total amount of light received.

### 3.4 Light distribution effects fade at smaller spatial scale (H4)

At the subplot level, none of the coefficients that were significant at the plot level (Fig. 3) remained significant, except for the negative effect of light profile slope on gap fraction and its positive effect on sapling abundance (SI, Fig. S3). To understand this loss of signal at finer scale, we compared the temporal (within-day) and spatial variability of the three selected light descriptors (SI, Fig. S4). Within plots, temporal variability was of the same order of magnitude as spatial variability for the Gini index and the light profile slope, and exceeded it for the variability in mean radiative budget (SI, Fig. S4). Light conditions simulated at a single time may therefore poorly represent fine-scale variations in the light environment, masking relationships between light and regeneration metrics at this scale.

### 3.5 Low redundancy of light distribution metrics and adult layer composition and structure (H5)

Together, light distribution metrics and adult layer descriptors (adult species richness, mean adult diameter and number of adult trees) explained 42% of the variation in the main regeneration metrics (total species richness, total abundance, and rumple index) in a redundancy analysis (adjusted *R*^2^ = 0.42, *p <* 0.01). Variation partitioning showed that the explained variation was split almost equally between the adult layer alone (adjusted *R*^2^ = 0.18, *p <* 0.05, jackknife 95% CI [*−*0.22, 0.58]) and light metrics alone (adjusted *R*^2^ = 0.18, *p <* 0.05, jackknife 95% CI [*−*0.22, 0.58]), and less than 6% was shared between the two sets of variables.

This pattern differed, however, among the regeneration metrics considered (Fig. 4A). The redundancy analysis models for each regeneration metrics were significant for regeneration richness (adjusted *R*^2^ = 0.51, *p <* 0.05) and complexity (adjusted *R*^2^ = 0.43, *p <* 0.05), but not for abundance (*p* = 0.11). The adult layer explained the largest share of variation in richness (adjusted *R*^2^ = 0.36, *p <* 0.05) and abundance (adjusted *R*^2^ = 0.23, *p >* 0.1, non-significant), whereas light alone explained very little of the variation in these two metrics (adjusted *R*^2^ = 0.03 and 0.05, respectively, both non-significant). Conversely, complexity was almost entirely explained by light (adjusted *R*^2^ = 0.46, *p <* 0.05), with no contribution of the adult layer alone (adjusted *R*^2^ *<* 0). The variation shared between light and the adult layer was moderate for richness (adjusted *R*^2^ = 0.12), and small for abundance and complexity (adjusted *R*^2^ = 0.04 and 0.01, respectively). Adult richness was the strongest predictor of regeneration richness (individual adjusted *R*^2^ = 0.43, *p <* 0.01), followed by the horizontal heterogeneity of light (Gini index; individual adjusted *R*^2^ = 0.09, *p >* 0.1; Fig. 4B). Regeneration abundance was mainly explained by light quantity (*i.e.* mean radiative budget; individual adjusted *R*^2^ = 0.19, *p <* 0.05), followed by adult richness (individual adjusted *R*^2^ = 0.15, *p <* 0.1). In contrast, regeneration complexity (*i.e.* rumple index) was mainly explained by the vertical light profile (slope at 4.5 m; individual adjusted *R*^2^ = 0.45, *p <* 0.01), with all other predictors contributing little (individual adjusted *R*^2^ *≤* 0.03).

**Figure 4:**
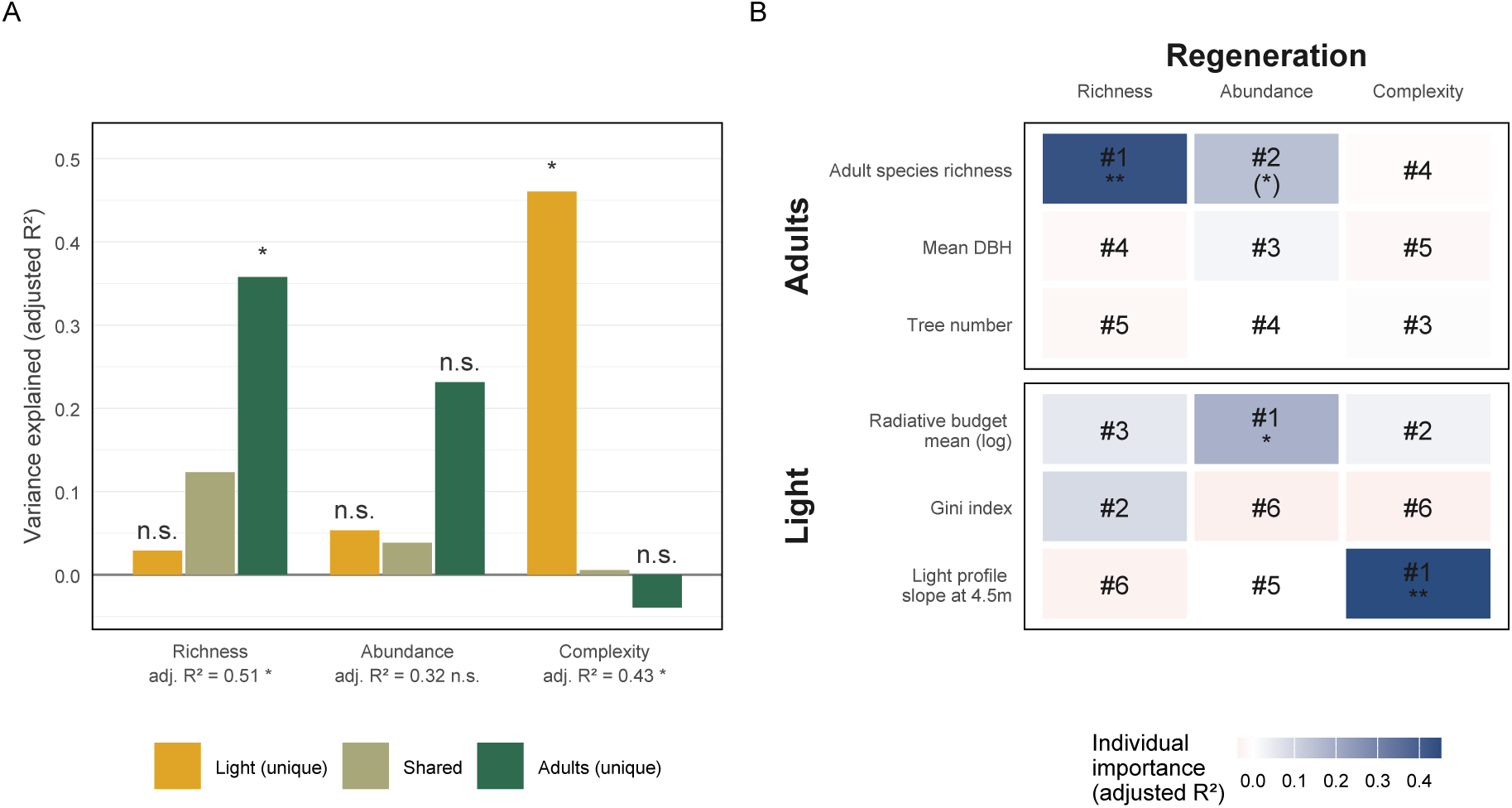
Variation partitioning from redundancy analyses of three regeneration layer metrics (richness, abundance and complexity). (A) Proportion of variance explained by light descriptors alone, adult layer descriptors alone, and shared fraction. Values are adjusted *R*^2^; negative values, which can occur after adjustment, should be interpreted as zero explained variance. (B) Ranking of predictor importance in the redundancy analyses based on marginal adjusted *R*^2^. Significance levels are given above the bars and below the rank numbers (*** *p <* 0.001, ** *p <* 0.01, * *p <* 0.05, (*) *p <* 0.1, ns: not significant).

## 4 Discussion

In this study, we combined terrestrial laser scanning (TLS) and field surveys to investigate how light shapes forest regeneration, using 20 forest plots in central Germany as proof of concept. By coupling simultaneous TLS acquisitions and regeneration surveys with a radiative transfer model we characterised the full 3D light distribution in each plot and related it to the quantity, composition and complexity of the regeneration layer. This addressed two challenges: an ecological one, namely how fine-scale light distribution shapes regeneration as posited by our hypotheses; and a technical one, namely coupling TLS-based light simulations with regeneration surveys, which to our knowledge had not been done before. Below, we discuss how our results address each challenge and how high-resolution data can help tackle the regeneration bottleneck. We first discuss the respective roles of light quantity and heterogeneity (H2, H3) and their independence from the adult layer (H5), then the complementarity of TLS- and survey-derived metrics (H1) and the effect of spatial scale (H4).

### 4.1 Fine-scale light distribution explains regeneration composition, quantity and complexity

We expected light quantity to drive how much regeneration develops (H2) and light heterogeneity to drive its composition and structural complexity (H3). Our results partially support this division.

Light quantity and horizontal light heterogeneity were consistently associated with regeneration composition: total and sapling richness increased with both mean radiative budget and the Gini index, with comparable effect sizes, although only marginally for saplings (Fig. 3). These two relationships, however, likely reflect different mechanisms.

Because light quantity also increased abundance, consistent with H2, its effect on richness may be partly driven by increases in the number of individuals rather than enhanced species coexistence: larger pools of individuals typically contain more species, in line with the “more individuals” hypothesis (Storch et al. 2018). Similarly, increased light in canopy gaps has been shown to increase sapling densities but not species richness after controlling for the higher abundance (Hubbell et al. 1999; Sharma et al. 2016). The absence of a detectable relationship between light and community-weighted shade tolerance is also consistent with an abundance-mediated response rather than strong filtering according to species’ light requirements; if light had acted as a functional filter (Niinemets and Valladares 2006) we would expect higher community-level shade tolerance in shaded sites and vice-versa (Lusk and Laughlin 2017). The effect of light quantity on richness, which was not predicted by either H2 or H3, is therefore compatible with it: light quantity likely acts on abundance rather than directly on composition itself. This holds, however, only for the closed-canopy conditions we sampled; functional filtering by light may emerge over wider light gradients (see Section 4.3).

Light horizontal heterogeneity, in contrast with light quantity, was not associated with abundance. Consistent with the resource heterogeneity hypothesis, heterogeneous light may instead provide a wider range of microsites, allowing species with different light requirements to establish within the same plot. This supports (H3) for composition, but only for richness: neither Shannon diversity nor community-weighted shade tolerance responded to horizontal heterogeneity. Our finding also agrees with the generally positive heterogeneity–richness relationships reported across taxa (Stein et al. 2014), but contrasts with earlier studies on tree regeneration (Macdougall 1992; Nicotra et al. 1999) and with Dormann et al. (2020), which found light availability more influential than light heterogeneity for understory diversity, possibly because their relative importance depends on stand age and disturbance regime (Bartels and Chen 2010).

Light heterogeneity was also associated with regeneration structure. Contrary to H2, space filling was not driven by light quantity alone, as gap fraction decreased with both horizontal (Gini index) and vertical (light profile slope) heterogeneity (Fig. 3). Since abundance did not respond to heterogeneity, these effects relate to space filling rather than the number of individuals. One possible explanation is that heterogeneous light distributions create well-lit patches where greater irradiance favours disproportionate sapling growth and vegetation development (Montgomery and Chazdon 2002; Orman et al. 2021; Umaña et al. 2021). Moreover, following H3, vertical light heterogeneity was associated with all complexity metrics, in contrasting directions (Fig. 3). Where light increases rapidly with height, height gain is strongly rewarded, which may favour stratified growth and explain the higher rumple index and foliage height diversity. The negative relationships with the coefficient of variation of plant area density and the vertical distribution of regeneration are more difficult to interpret, but echo recent evidence of inconsistencies among structural complexity metrics (Kent et al. n.d.). The consistent signal across all metrics nonetheless indicates that vertical light heterogeneity matters for regeneration complexity.

However, light is only one of the drivers of regeneration. When light and adult-layer descriptors were analysed jointly, each group alone accounted for a similar share of the variation in regeneration, and little was shared between them, in line with H5. This overall pattern, however, masked contrasting responses (Fig. 4A). Richness was mainly explained by the adult layer, and in particular by adult richness (Fig. 4B), consistent with the role of adult trees as seed sources; light characterises the resource environment, whereas adult composition partly determines which species are available for recruitment (Kroiss and HilleRisLambers 2015; Wright et al. 2005). This predominance of adult composition matches the findings of Tinya et al. (2019), whose study examined the role of more than 40 stand descriptors on regeneration composition. For richness, light contributed little on its own and most of its signal was shared with the adult layer, so the light–richness relationships discussed above cannot be fully separated from adult composition, and H5 was not supported for this dimension. Regeneration complexity showed different results: it was almost entirely explained by light, mainly vertical heterogeneity, with no contribution of the adult layer alone and almost no shared fraction (Fig. 4A,B). H5 was therefore supported for regeneration structure but not for composition: light captured a dimension of structure that stand-level descriptors of the adult layer did not. The large unexplained variance nonetheless indicates that important additional filters were not captured. Browsing can strongly limit recruitment (Borkowski et al. 2017; Kuijper et al. 2010; Unkule et al. 2022); seed availability was only approximated through adult richness and abundance (Qiu et al. 2022); and below-ground resources were not measured, although fine-scale heterogeneity in soil nutrients and moisture can affect seedling growth and survival independently of light (Liang et al. 2024; Martini et al. 2020; Su et al. 2022). Accounting for these factors is therefore likely essential to quantify the role of light relative to other drivers of regeneration (Kuijper et al. 2010).

### 4.2 High-resolution 3D data can help overcome some of the technical obstacles to understanding regeneration

Consistent with H1, TLS-derived metrics captured dimensions of the regeneration layer that field surveys miss, particularly space filling and structural complexity (Fig. 2). The first PCA axis driven mainly by TLS-derived metrics was also the one that best discriminated plots according to their visually assessed regeneration cover, further supporting the ecological relevance of a 3D characterisation of the regeneration layer. This characterisation also proved important for investigating light–regeneration relationships, as many TLS-derived metrics were significantly related to light distribution (Fig. 3). The added value of TLS for characterising regeneration and its complexity has already been recognised (Jarron et al. 2020; Petrovic et al. 2025; Puletti et al. 2021; Witzmann et al. 2025), but its complementarity with survey-derived metrics has, to our knowledge, not yet been demonstrated (but see Ferrara et al. 2023). One limitation, however, is that the regeneration layer was delineated using a height threshold rather than individual-tree segmentation (albeit with adult trunks removed). Consequently, TLS-derived metrics may include shrubs and lower branches of larger trees, and may not strictly be linked to seedlings and saplings. Individual-based segmentation is feasible for TLS data (Lowe and Stepanas 2021), but remains time-consuming, particularly for small trees. Extending this approach would allow structural metrics to be attributed more precisely to juvenile trees and linked to individual growth and species identity.

A major contribution of TLS to the study of light effects is that it can be coupled with 3D radiative transfer models to simulate 3D light distribution at fine resolution. Although such simulations have previously been developed in forest environments (Béland and Kobayashi 2024; Kükenbrink et al. 2021; Liu et al. 2024; Witzmann et al. 2024), they have not been applied to understand forest regeneration. Here, light quantity, horizontal heterogeneity and vertical heterogeneity provided distinct insights into the light–regeneration relationship (Fig. 3), extending beyond the spatial information typically available from point sensors or hemispherical photographs (Shen et al. 2020). Yet, contrary to H4, the fine spatial resolution of this approach was not fully exploited, as relationships observed at the plot scale were not evident at the subplot scale (Fig. S3). A likely explanation is the temporal variability of light, which we quantify in our analysis for one day, but did not examine its impact on regeneration. A patch fully sunlit during the short simulation window may be heavily shaded at other times, so a single simulation can misrepresent its average light conditions. Such variability may average out at the plot scale but not necessarily at the subplot scale. Consistently, within-plot temporal variability of light was at least as large as its spatial variability (Fig. S4). However, greater stochasticity in local recruitment and historical changes in canopy structure could also contribute to weaker fine-scale relationships (Tinya and Ódor 2016). Fully leveraging the 3D detail of TLS-based simulations will also require considering the seasonal timing of light, which was not explored here as we had only a single acquisition date. In temperate deciduous forests, understory woody plants that leaf out before canopy closure can receive from roughly a third to almost all of their annual irradiance in spring (Augspurger et al. 2005), and this may also be key for survival in the regeneration layer. A leaf-on simulation may therefore miss the periods and the fine-scale light patterns that matter most for regeneration. More generally, regeneration integrates light over multiple years, whereas our TLS acquisition provides a single snapshot. Exploiting fine-resolution light simulations will thus require refining their temporal dimension through time-integrated simulations and repeated TLS acquisitions that track canopy phenology and structural change (Calders et al. 2015; Maeda et al. 2025), in line with the longstanding call for multi-year data on early recruitment stages (Clark et al. 1999).

### 4.3 Moving forward to characterise the mechanisms driving regeneration

Our approach paves the way for using high-resolution data to better understand forest regeneration, a critical bottleneck in forest dynamics (Hanbury-Brown et al. 2022; Lines et al. 2020). Because regeneration was also surveyed in the field, the light–regeneration relationships were tested against ground-truth data on regeneration structure and composition, which provides a form of validation of the method. Several technical and ecological aspects should be considered in future applications. First, consistent with the literature, our results point to the importance of the temporal dimension of light (Augspurger et al. 2005). Future studies should therefore quantify light distribution at finer time steps and at key periods of the growing season, such as leaf-out, mid-season and drought periods. As simulating more time-steps can be computationally demanding, trade-offs in model complexity may be needed: simpler approaches such as ray tracing models (Courbaud et al. 2015; Jonard et al. 2020; Webster et al. 2023) offer shorter simulation times at the cost of some physical detail. Second, these models should be calibrated and validated in the field, both against light sensors (Badouard et al. 2025; Ligot et al. 2014) and for key parameters such as wood optical properties and leaf angle distribution. Third, our plots were all located in closed-canopy, unmanaged forest of similar stand age, within a few kilometres of each other (see Section 2.1). Such stands are likely to encompass only part of the light gradient found in temperate forests, which may have limited the expression of contrasting species responses, that reportedly become more apparent under open canopies or following disturbance (Bartels and Chen 2010; Carreño-Rocabado et al. 2012). Extending the approach to managed and disturbed stands, and to other forest types and biomes, would allow wider gradients of light availability and heterogeneity to be explored, and would test whether the respective roles of light quantity and heterogeneity found here hold beyond closed-canopy forest. Finally, a fuller understanding of the regeneration layer requires assessing drivers other than light. In particular, seed production and dispersal could be measured directly, for instance with seed traps, rather than approximated through adult richness (Clark et al. 1999; Gratzer et al. 2022; Kroiss and HilleRisLambers 2015); browsing effects could be quantified with exclosures (Kuijper et al. 2010); and competition with the herbaceous layer could be assessed through field surveys or LiDAR-derived descriptors of the lowest vegetation strata (Lenoir et al. 2022).

## Data availability statement

All resources needed to reproduce the analyses and figures are archived in a Dryad repository. The raw terrestrial laser scanning (TLS) point clouds and DART light simulation outputs are too large to archive for all 20 plots. We therefore provide the TLS processing and light simulation files for one plot in the same repository, so the full workflow can be reproduced. All other data are available from the corresponding author on request.

## Supporting information

Supplementary material (methods and results)

## Notes

https://github.com/annebaranger/lightreg-paper

### Competing Interest Statement

The authors have declared no competing interest.

### Funding

- UK Research and Innovation: MR/Y033981/1

