## Supplementary material (methods and results) for "Fine-scale light distribution shapes temperate forest regeneration composition and structure: insights from terrestrial laser scanning and 3D radiative transfer modelling"

December 1, 2026

### 1 Description of plots sampled

| Plot code | Dominant tree species | Species list | TLS scans | Regeneration subplots |
|---|---|---|---|---|
| GER01 | 1 | Fagus sylvatica | 36 | 3 |
| GER02 | 1 | Fagus sylvatica | 35 | 3 |
| GER06 | 2 | Fagus sylvatica, Quercus petraea | 32 | 3 |
| GER09 | 3 | Acer pseudoplatanus, Fagus sylvatica, Fraxinus excelsior | 36 | 2 |
| GER10 | 2 | Fagus sylvatica, Fraxinus excelsior | 34 | 3 |
| GER11 | 2 | Fagus sylvatica, Fraxinus excelsior | 33 | 3 |
| GER12 | 4 | Fagus sylvatica, Acer pseudoplatanus, Fraxinus excelsior, Quercus petraea | 37 | 3 |
| GER13 | 4 | Quercus petraea, Carpinus betulus, Fraxinus excelsior, Fagus sylvatica | 32 | 3 |
| GER14 | 3 | Picea abies, Acer pseudoplatanus, Fagus sylvatica | 35 | 2 |
| GER18 | 4 | Fraxinus excelsior, Acer pseudoplatanus, Fagus sylvatica, Acer platanoides | 34 | 2 |
| GER19 | 4 | Fagus sylvatica, Quercus petraea, Tilia cordata, Acer pseudoplatanus | 34 | 3 |
| GER20 | 2 | Fraxinus excelsior, Fagus sylvatica | 33 | 3 |
| GER21 | 1 | Fagus sylvatica | 34 | 3 |
| GER27 | 3 | Fraxinus excelsior, Fagus sylvatica, Acer pseudoplatanus | 33 | 1 |
| GER29 | 2 | Fagus sylvatica, Fraxinus excelsior | 34 | 3 |
| GER32 | 3 | Fagus sylvatica, Fraxinus excelsior, Acer pseudoplatanus | 37 | 3 |
| GER34 | 3 | Fraxinus excelsior, Carpinus betulus, Fagus sylvatica | 37 | 1 |
| GER35 | 4 | Fagus sylvatica, Quercus petraea, Carpinus betulus, Picea abies | 36 | 2 |
| GER37 | 4 | Fagus sylvatica, Acer pseudoplatanus, Fraxinus excelsior, Quercus petraea | 33 | 3 |
| GER38 | 2 | Fagus sylvatica, Fraxinus excelsior | 37 | 1 |

Table S1: List of the twenty plots that were sampled, with the number of dominant tree species and the number of TLS scans and regeneration subplots.

### 2 AMAPVox settings

Terrestrial laser scanning data were voxelised with AMAPVox v2.4.2 (Vincent et al. 2017), run in batch mode from R (AMAPVox R package v2.4.1). For each plot, the single scans (RIEGL VZ-400i, RXP format) were placed in a common coordinate system using their scan orientation and position (SOP) matrices from the RiSCAN Pro project. The plot bounding box was divided into cubic voxels of 0.25 m. Laser beam geometry followed the VZ-400i specification provided by AMAPVox (7 mm exit diameter, 0.35 mrad divergence). To reduce computation time, 10% of the shots were randomly discarded. Echoes less than 0.25 m above a digital terrain model were removed, as were echoes with an apparent reflectance below -20 dB. Wood points were excluded by discarding all echoes within 0.25 m of a wood point filter (created beforehand from the wood mesh), so that the estimates refer to leaf rather than total plant area. Echoes of multi-return pulses were given equal weights summing to one. The local attenuation coefficient was estimated in each voxel with the free path length estimator, including its bias corrections for element size and low sampling (Pimont et al. 2018). Plant area density (PAD) was then derived as the attenuation divided by the leaf projection function $G(\theta)$. $G(\theta)$ was evaluated at the mean beam zenith angle of each voxel under a plagiophile leaf angle distribution. Voxels crossed by fewer than 10 pulses were treated as missing, and PAD values above 5.5 $m^2.m^{-3}$ were capped. Missing voxels were filled with the mean PAD of well-sampled voxels (fewer than 10 pulses) within 0.6 m. Where no such neighbour existed, they were assigned the median PAD of all well-sampled voxels.

### 3 Selection of light metrics

In addition to the three light metrics presented in the main text, we computed three other metrics, one for each light dimension.

**Light quantity.** Extinction at a reference height of 4.5 m, just above the regeneration layer, was derived from the vertical light profile of the plot or subplot. The profile was obtained by summing the radiative budget of all columns of the plot or subplot in each 0.25 m layer, $RB(z)$. Extinction was then calculated relative to its maximum, $Ext(z) = 1 - RB(z)/\max_z RB(z)$, and linearly interpolated at 4.5 m.

**Horizontal heterogeneity.** Horizontal heterogeneity of light was described by two metrics computed on the column-wise radiative budget of the regeneration layer. The first is the coefficient of variation of the 0-4.5 m layer radiative budget, described above. The second is the Gini coefficient of the 0-4.5 m layer radiative budget:

$$G = \frac{2\sum_{i=1}^{n} i\, RB_{(i)}}{n\sum_{i=1}^{n} RB_{(i)}} - \frac{n+1}{n}, \tag{1}$$

where $RB_{(i)}$ are the radiative budget values in the 0-4.5 m layer sorted in increasing order and $n$ the number of values. $G$ is 0 when light is evenly distributed among columns and tends to 1 when it is concentrated in a few columns, such as canopy gaps.

**Vertical heterogeneity.** We used the deviation from a big-leaf model to quantify how far the vertical light distribution differs from that of a horizontally and vertically homogeneous canopy by comparing the observed profile with a simulated turbid medium profile of the same plant area index (PAI). The observed profile was the mean radiative budget of the unit in each layer, from the ground to the canopy top. The canopy top was defined as the highest layer with non-zero mean PAD. The reference profile assumed the same PAI, $L = \sum_z \overline{\mathrm{PAD}}(z)\,\Delta z$, uniformly distributed between the ground and the canopy top. Its light profile followed Beer–Lambert extinction, $RB_{\mathrm{BL}}(z) = \exp\left[-k\,L_{\mathrm{cum}}(z)\right]$, where $L_{\mathrm{cum}}(z)$ is the cumulative PAI from the canopy top to the middle of layer $z$ and $k = 0.5$ used as a conventional reference (Kükenbrink et al. 2021). Both profiles were scaled to 1 in the top layer. The deviation was the sum over layers of their absolute difference, $\sum_z |RB_{\mathrm{obs}}(z) - RB_{\mathrm{BL}}(z)|$.

Table S2: Light distribution metrics derived from DART simulations.

| Dimension | Metric | Definition |
| --- | --- | --- |
| Quantity | Mean radiative budget (log) | Mean of column RB summed over 0–4.5 m |
| | Extinction at 4.5 m | $1 - RB(z)/\max RB$ of the unit profile at 4.5 m |
| Horizontal heterogeneity | RB coefficient of variation | CV of column RB summed over 0–4.5 m |
| | Gini index | Gini coefficient of column RB summed over 0–4.5 m |
| Vertical heterogeneity | Light profile slope | $-\mathrm{d}E/\mathrm{d}z$ at 4.5 m |
| | Deviation from big leaf | $\sum_z \lvert RB_{\mathrm{obs}} - RB_{\mathrm{BL}} \rvert$ |

To identify correlations in the six light distribution metrics, we performed a principal component analysis together with pairwise correlations. Variables were scaled and centred and pairwise correlations were tested with Pearson correlations. Because the two descriptors within each light dimension were strongly correlated (see Fig. S1) , we retained one representative metric per dimension for subsequent analyses: mean radiative budget for light quantity, Gini index for horizontal heterogeneity, and light profile slope for vertical heterogeneity (Table S2). This choice was made to favour variables with straightforward ecological interpretation. Differences in standardised light metrics and in the plant material distribution (PAD above regeneration layer and its coefficient of variation) among cover classes were tested with Kruskal-Wallis tests. P-values were Bonferroni-adjusted across the eight comparisons.

### 4 Supplementary results

#### 4.1 Light quantity, vertical and horizontal heterogeneity are the main dimensions of light distribution

The first two axes of the PCA of light descriptors accounted for 87.6% of the total variance (PC1: 65.2%; PC2: 22.4%; see Fig. S1). PC1 contrasted plots with a high mean radiative budget (*i.e.* high light quantity) and a high Gini index (*i.e.* strong horizontal heterogeneity) with plots showing high mean extinction (*i.e.* low light quantity) and a steep light profile slope at 4.5 m (*i.e.* strong vertical heterogeneity), and can thus be interpreted as a gradient from high understory light quantity and horizontal heterogeneity, to low light quantity and high vertical heterogeneity. Within each of the three dimensions of the light environment (quantity, horizontal heterogeneity, and vertical heterogeneity), descriptors were strongly correlated, revealing substantial redundancy (Pearson correlation $r = 0.97$, $-0.93$, and $-0.69$, respectively; all Bonferroni-adjusted $p < 0.01$).

We further compared the three regeneration cover categories across these six light descriptors and two descriptors of plant material distribution (see Supplementary information (SI), Fig. S2). Regeneration cover differed significantly with light quantity, namely mean extinction at 4.5 m (Kruskal–Wallis tests with Bonferroni correction, p-value $p =< 0.05$) and mean radiative budget ($p < 0.05$), and with vertical light heterogeneity, as measured by the big-leaf difference ($p < 0.05$). Among plant material descriptors, regeneration cover also differed with the coefficient of variation of PAD ($p < 0.01$).

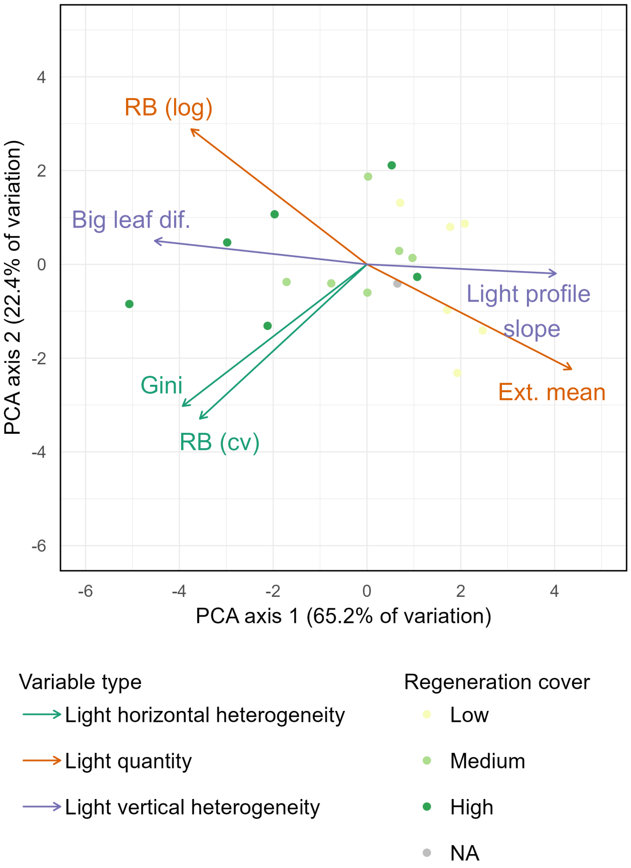


Figure S1: First factorial plane of the principal component analysis of light distribution descriptors. Points are forest plots, coloured by regeneration cover category based on field visual assessment. Arrows show the loadings of the descriptors and their colors indicate the variable type. Abbreviations: Big leaf dif., difference between simulated light extinction and big leaf profiles; Ext. mean, mean extinction of the top of the regeneration layer (4.5m); Gini, Gini index of the regeneration layer; Light prof. slope, slope of the light extinction profile at the top of the regeneration layer; RB(CV), coefficient of variation of the radiative budget in the regeneration layer; RB(log), log of the mean radiative budget of the regeneration layer.

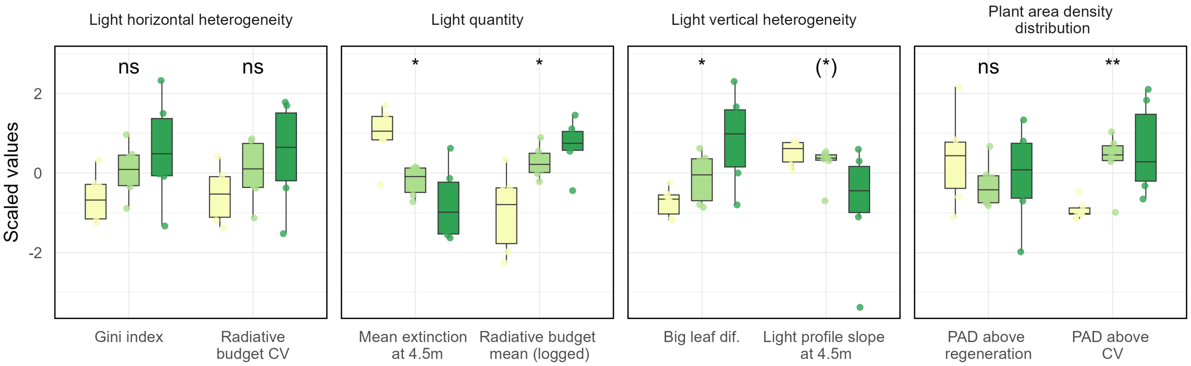


Figure S2: Distribution of light distribution metrics and plant area density (PAD) metrics across the three regeneration cover categories, which were based on visual assessment. Metrics are grouped by light distribution dimension (light quantity, horizontal heterogeneity and vertical heterogeneity) and by PAD distribution (PAD above the regeneration layer and its coefficient of variation). Values are standardised (z-scores). Differences among categories were tested with Kruskal–Wallis tests with Bonferroni correction (*** $p < 0.001$, ** $p < 0.01$, * $p < 0.05$, (*) $p < 0.1$, ns: not significant).

#### 4.2 Light distribution effects fades at smaller spatial scale

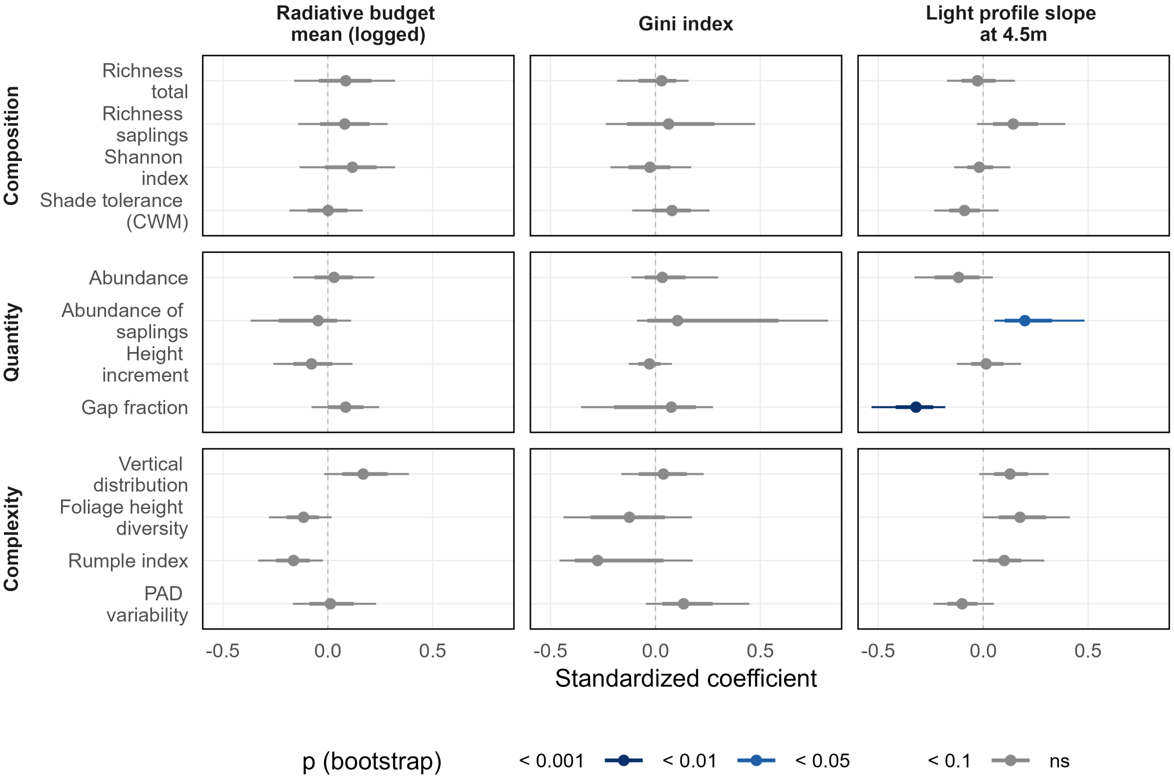


Figure S3: standardised coefficients of the linear models relating regeneration metrics to light distribution metrics at the subplot level. Each row corresponds to a regeneration metric (response variable) and each column to a light distribution metric (explanatory variable). Points show the mean bootstrap estimate of each coefficient; thick segments show the 50% bootstrap percentile intervals and thin segments the 95% bootstrap percentile intervals. Colours indicate the significance level of the bootstrap p-values.

#### 4.3 Comparison of temporal and spatial variability

Figure S4 shows the temporal variability of different light distribution metrics compared to the spatial variability.

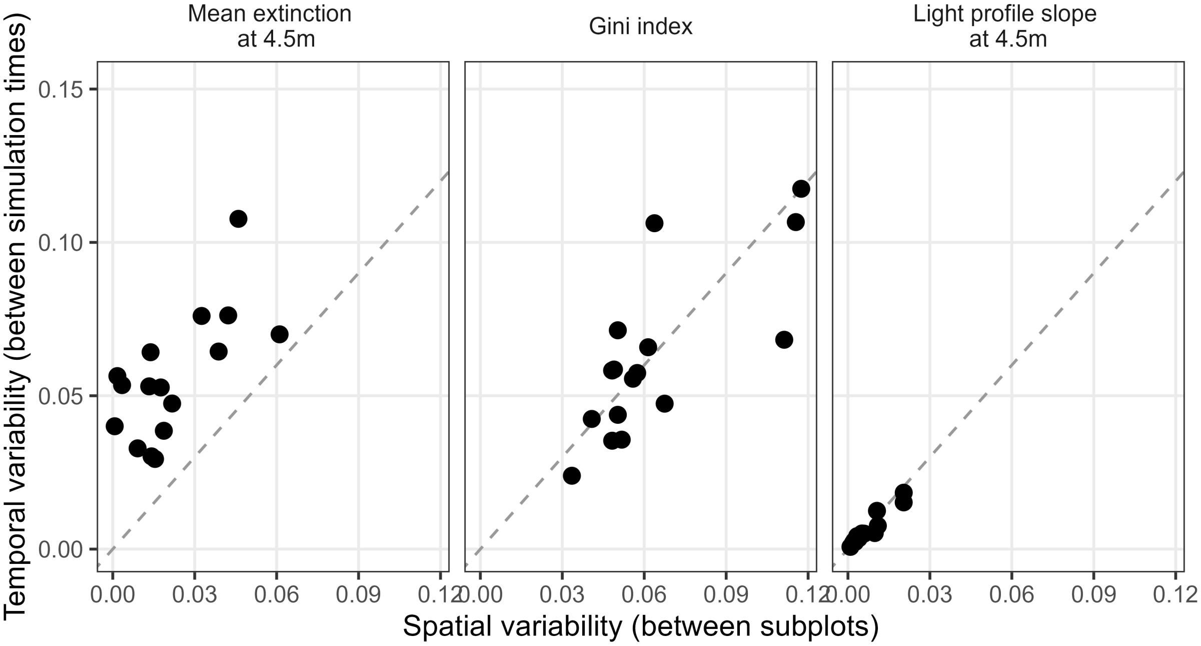


Figure S4: Temporal versus spatial variability of light metrics within plots. Each point is one plot (n = 20). We computed three light metrics from the DART radiative budget for each subplot and each simulation time: mean light extinction at 4.5 m, the Gini index of the horizontal distribution of the radiative budget, and the slope of the vertical light profile at 4.5 m. Spatial variability (x-axis) is the standard deviation of a metric across the subplots of a plot at a given simulation time, averaged over simulation times. Temporal variability (y-axis) is the standard deviation of a metric across simulation times within a subplot, averaged over subplots. The dashed line is the 1:1 line. Points above it are plots where the metric varies more between simulation times than between subplots. Points below it are plots where spatial variation dominates. Both axes are in the units of each metric.

#### 4.4 Adult layer metrics effects on the regeneration layer metrics

Figure S5 shows the standardised coefficient of the linear model relating regeneration metrics to adult layers metrics.

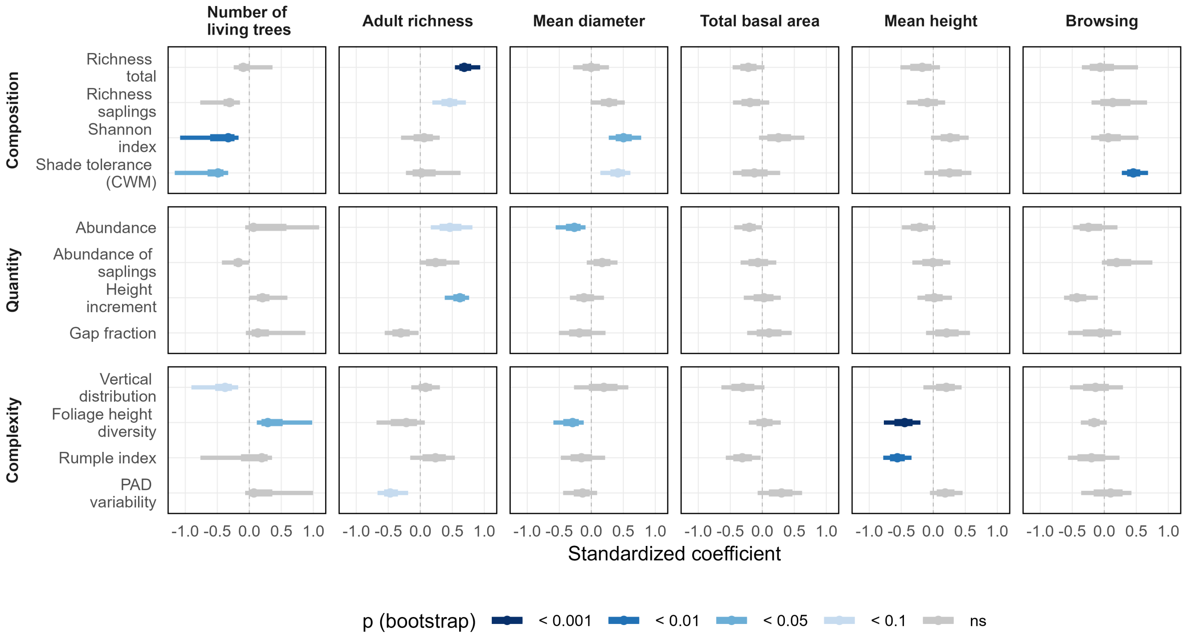


Figure S5: standardised coefficients of the linear models relating regeneration metrics to adult layer metrics. Each row corresponds to a regeneration metric (response variable) and each column to an adult layer metric (explanatory variable). Points show the mean bootstrap estimate of each coefficient; thick segments show the 50% bootstrap percentile intervals and thin segments the 95% bootstrap percentile intervals. Colors indicate the significance level of the bootstrap p-values.
